# Tibiofemoral Joint Angle Measurement as a Novel Method to Assess Radiation-Induced Skin Fibrosis Severity in C3H/HeJ Mice

**DOI:** 10.64898/2026.12.03.771139

**Authors:** Pierre-Antoine Bissey, Justin Williams, Wei Shi, Kenneth W. Yip, Fei-Fei Liu

## Abstract

Approximately half of cancer patients undergo radiotherapy, and radiation-induced skin fibrosis is one of the most common late toxicities. The pathogenesis underlying radiation fibrosis remains incompletely understood, and one key challenge is the limited number of preclinical tools available for studying this process. To address this need, we developed a non-invasive method to measure the tibiofemoral joint angle as a functional surrogate for fibrosis following hindlimb irradiation in murine models. This three-step approach integrates controlled immobilization using a custom-designed restraint apparatus, serial X-ray imaging, and quantitative angle measurement to ensure reproducibility and minimize operator-dependent variability. Using a single 40 Gy dose in C3H/HeJ mice, this method captured dynamic changes in limb contracture, revealing an acute phase of maximal stiffness at 4 weeks post-irradiation, followed by partial recovery and progression to a chronic phase. Functional impairment correlated with increased dermal collagen deposition, confirmed by histological staining and elevated pro-collagen 1α1 levels at end points. This approach enables sensitive, longitudinal monitoring of fibrosis progression and provides a practical platform for mechanistic studies and evaluation of therapeutic interventions.

## INTRODUCTION

Radiation therapy (RT) remains a cornerstone of cancer treatment, with approximately 50% of patients undergoing RT at some point during the course of their disease^1^. Although highly effective for tumor control, RT is often associated with late toxicities that can significantly impair long-term quality of life^2^. Among these toxicities, radiation-induced skin fibrosis (RISF) is one of the most common and debilitating complications. RISF is characterized by progressive thickening and stiffening of irradiated skin, loss of elasticity, impaired vascularization, and in severe cases, pain and restricted mobility^3^. Clinical onset may occur months to years after treatment^4^. Despite advances in image-guided delivery and fractionation strategies designed to minimize normal tissue damage, RISF still develops in nearly 60% of patients exposed to radiation^5^. To date, there are no effective therapies^6,7^, highlighting an urgent need for robust tools to study the mechanisms underlying RISF in order to develop effective treatments.

*In vivo* models of RISF using rats^8–10^, rabbits^11–13^, pigs^14^, and mice^15–20^ commonly rely on either single high-dose or fractionated irradiation regimens applied to the dorsal skin or hindlimb, with fibrosis typically assessed by collagen deposition at experimental endpoints. Despite increasing interest in the field, accurate and reproducible non-invasive methods for longitudinal monitoring of fibrosis remain limited. One commonly used approach involved pulling the irradiated and contralateral limbs to compare extension, while a related method uses a protractor to measure limb excursion^18,19,21–25^. These techniques are highly dependent on the force applied by the experimentalist; hence might be difficult to reproduce consistently across laboratories. Moreover, slight variations in body positioning, combined with inter-experimentalist variability, further limit the reliability of these approaches. To overcome these challenges, we developed a three-step method: (i) securing the mouse in a custom restraint apparatus with a standardized weight; (ii) acquiring weekly X-ray images; and (iii) measuring the tibiofemoral joint angle from the images. This method aims to establish a standardized and reproducible measurement for assessing the severity and progression of RISF in the mouse hindlimb, thereby providing a refined non-invasive technique for fibrosis assessment.

## RESULTS

### Developing a new custom restraint apparatus

We established an *in vivo* RISF model by delivering a single dose of 40 Gy to the left hindlimb of C3H/HeJ mice^22^ (Supplementary Figure 1). Leg contracture of an irradiated limb is commonly assessed by pulling both limbs either together or independently using a custom jig^26,27^ (Supplementary Figure 2). In order to improve measurement accuracy and reproducibility, attention was focused on controlling key components of mouse positioning, such as pelvic rotation, hip flexion, and spinal alignment. Based on a report of joint contracture in rabbits^11^, we hypothesized that measuring the tibiofemoral joint angle would further refine our model. A custom restraint platform was therefore designed to control hip flexion and pelvic rotation, that can also be fixed inside the Small Animal Image-Guided Irradiator (SmART+) (Figure 1A-C; Supplementary Figure 3).

**Figure 1.**
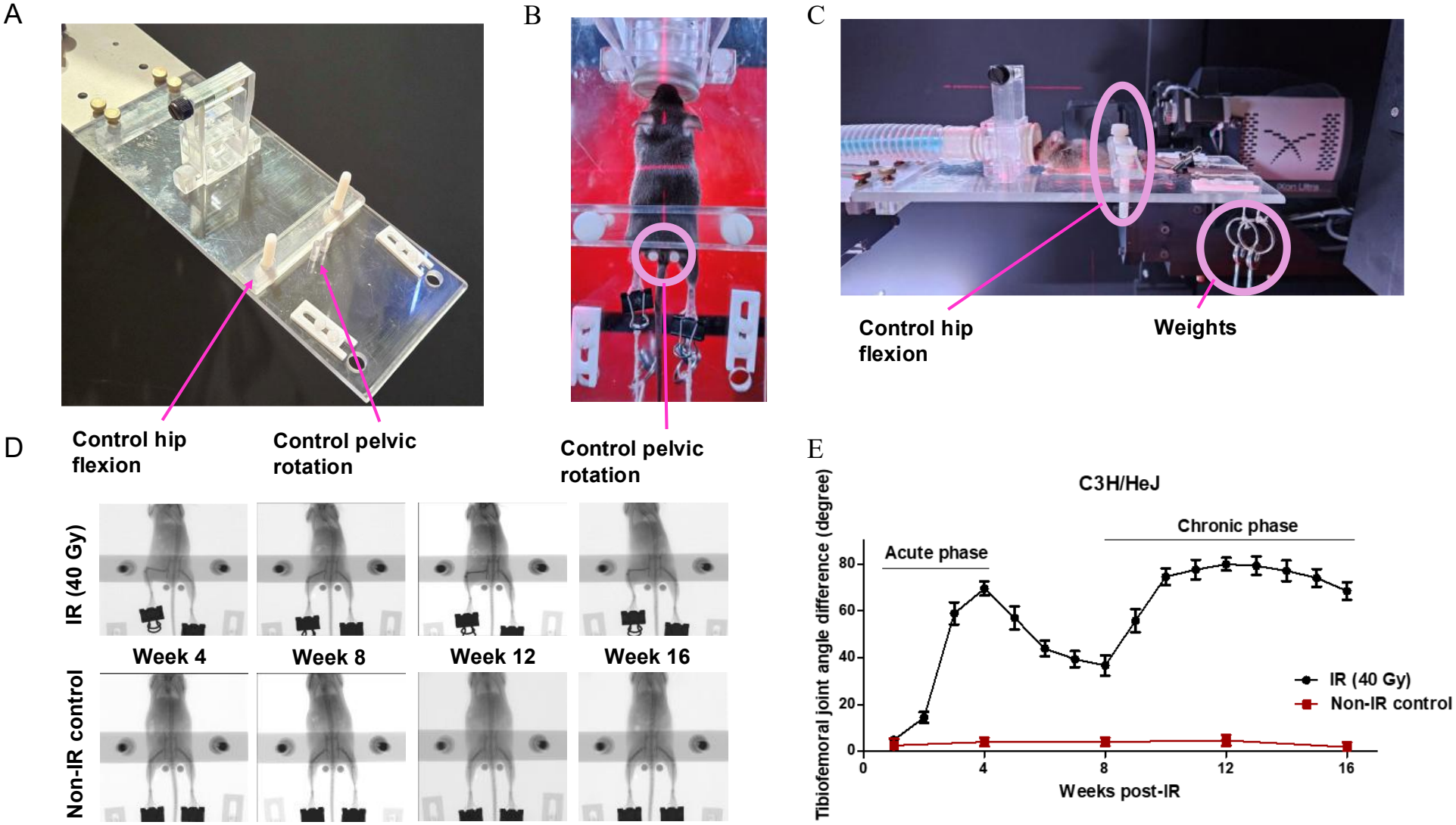
Progressive loss of tibiofemoral mobility after hindlimb irradiation. A–C: Restraint platform used for tibiofemoral joint angle assessment. A: Photograph of the custom restraint apparatus fixed inside the Smart+ irradiator. B: The guide pins prevent pelvic rotation. C: The transverse bar secures the hip and prevents hip flexion; the weights trigger leg extension. D: Representative X-ray images at different time points. E: Longitudinal tibiofemoral joint angle measurements, wherein an increasing difference represents greater contracture. Data are presented as mean ± SEM (IR n = 15; Non-IR control n = 5).

### X-ray images and tibiofemoral joint angle measurements

Taking advantage of the X-ray imaging feature of the SmART+ irradiator (Precision X-ray; Madison, CT), X-ray images of each animal were acquired weekly to confirm proper positioning (Figure 1D; Supplementary Figure 4A–C). These X-ray images were also used to measure the angle between the femur and tibia of both irradiated (IR) and non-irradiated (non-IR) legs under tension generated by a 7 g weight attached to each limb, which was sufficient to induce full leg extension (Figure 1D; Supplementary Figure 4C). In this configuration, a more obtuse joint angle corresponds to less contracture, whereas a more acute angle indicates greater contracture (or fibrosis) (Supplementary Figure 4B).

Tibiofemoral angle measurements revealed two phases (Figure 1E) that mirror clinical observations^28–30^: (i) an acute phase characterized by moist desquamation or ulceration (Supplementary Figure 5A), accompanied by increased stiffness (i.e., inability to fully extend the irradiated leg) peaking at 4 weeks post-IR (Figure 1E); and (ii) a chronic phase marked by pigmentary changes or non-healing ulceration (Supplementary Figure 5C), associated with a progressive increase in stiffness that plateaued through 16 weeks post-IR. Between these phases, there was a transient recovery period during which, leg mobility partially improved (Supplementary Figure 5B).

### Validating increased collagen deposition at experimental end point after irradiation

To determine whether stiffness correlated with collagen deposition at the experimental endpoint, skin from both IR and non-IR legs was analyzed using Masson’s trichrome staining, Picrosirius red staining, and pro-collagen 1α1 ELISA. Masson’s trichrome (Figure 2A–B), and Picrosirius red staining (Figure 2C–D) both revealed significantly increased collagen deposition in the dermis of IR legs compared with non-irradiated control legs or contralateral non-IR legs. This finding was confirmed by pro-collagen 1α1 ELISA, wherein IR skin exhibited higher levels of pro-collagen 1α1 than non-irradiated or contralateral non-IR skin (Figure 2E). Dermal thickness increased modestly after irradiation (Supplementary Figure 6A and 6C), whereas epidermal thickness increased significantly (Supplementary Figure 6B and 6C). Skin samples from matched non-irradiated control mice displayed collagen levels comparable to those observed in contralateral non-IR legs across all assays performed (Figure 2A–E).

**Figure 2.**
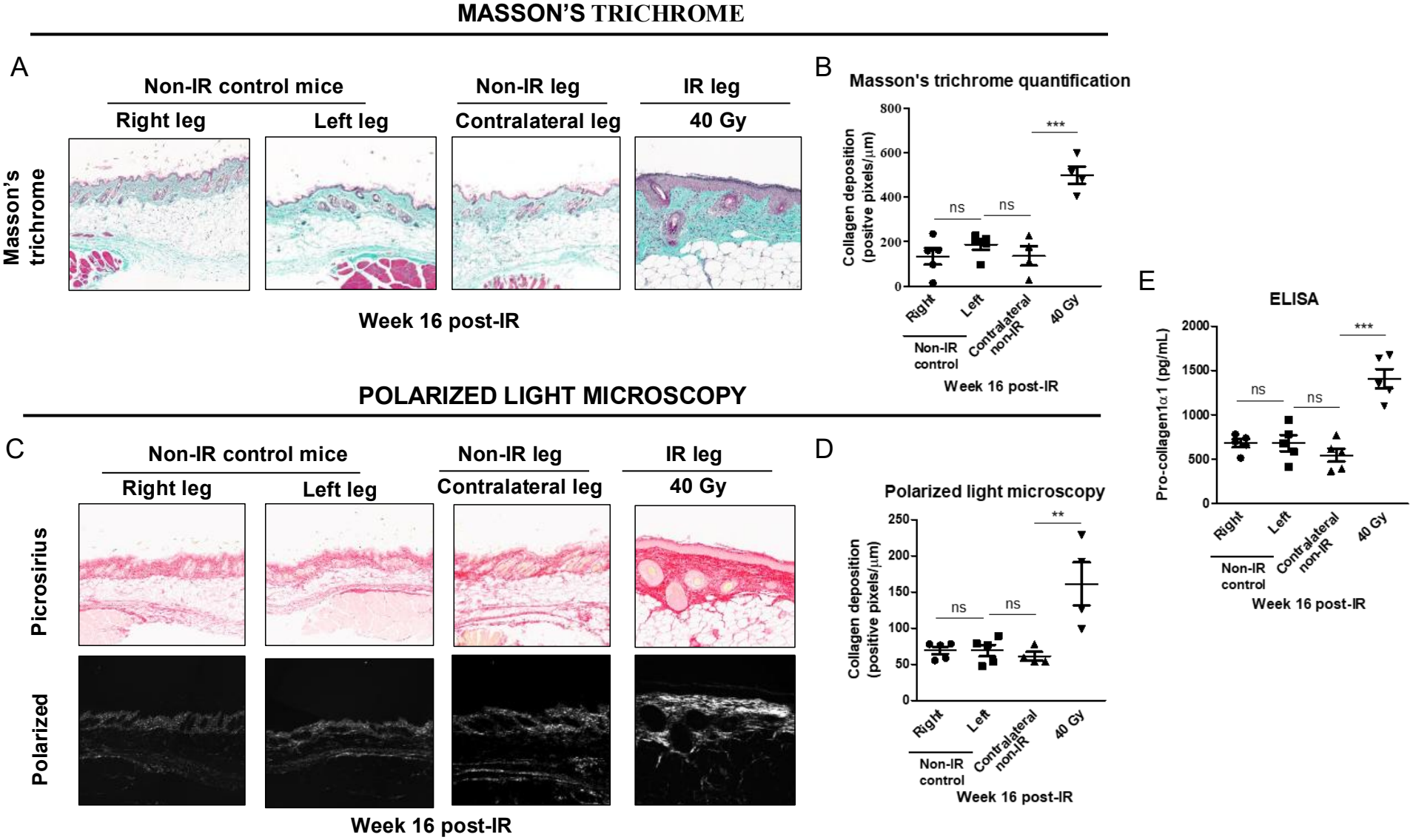
Dermal collagen deposition after hindlimb irradiation at 16 weeks. A–D: Histological analysis of dermal collagen deposition (Non-IR control n = 5; IR n = 4). Masson’s trichrome staining: A: Representative images; B: collagen quantification using Aperio software. Picrosirius red staining with polarized light microscopy: C: Representative images; D: collagen quantification using Halo software. E: ELISA quantification of pro-collagen 1α1 levels in harvested skin (Non-IR control n = 5; IR n = 5). Each data point represents an individual mouse; data are presented as mean ± SEM. ns, not significant; **P < 0.01; ***P < 0.001.

Collectively, these data revealed that an increase in the degree of contracture of the irradiated limb correlates with an increase in collagen deposition in the dermal layer.

## DISCUSSION

In this study, we established a robust and standardized three-step method to longitudinally assess RISF in mice. By combining controlled positioning using a custom restraint apparatus, weekly X-ray imaging, and quantitative measurement of the tibiofemoral joint angle, a non-invasive approach was developed that enables precise and reproducible monitoring of fibrosis progression over time.

A central feature of this approach is the improved control of mouse positioning. By standardizing pelvic rotation, hip flexion, and spinal alignment, the newly designed apparatus minimizes variability introduced by operator handling and animal posture, thus improving measurement consistency and sensitivity. As a result, tibiofemoral joint angle measurements revealed a biphasic pattern of contracture progression, consisting of an acute phase with maximal stiffness at approximately 4 weeks post-irradiation, followed by a transient recovery period, then a chronic phase characterized by progressive contracture that stabilized up to 16 weeks. This temporal pattern closely resembles clinical observations^28,30^ and has not been described in this model using previous methodologies. Among the mouse strains previously used to investigate temporal patterns of contracture, the most closely related to our C3H/HeJ model are C3H/He^31^, C3H/He SLC^25^, and C3H/HeMsNrsf^32^. All exhibited a progressive contracture pattern similar to our previous observation^22^. Although the discrepancy between these models and our findings may partially reflect differences in irradiation dose (C3H/He: 60 Gy^31^ *vs*. C3H/He SLC: 32 Gy^25^ *vs*. C3H/HeMsNrsf: 45 Gy^32^ *vs*. C3H/HeJ: 40 Gy), it might also be attributable to the improved standardization of mouse positioning enabled by the custom restraint apparatus.

The integration of X-ray imaging was critical for both ensuring consistent positioning and providing an objective measurement framework. Unlike manual or visually estimated techniques, this imaging-based approach reduces experimental bias and also allows retrospective validation of measurements. Importantly, longitudinal monitoring of the same animal enabled identification of dynamic phases of fibrosis development that would not be captured by endpoint analyses alone. These findings emphasize the importance of repeated measurements over time to accurately characterize progression of fibrosis.

Consistent with the functional measurements, histological and biochemical analyses confirmed increased collagen deposition in irradiated skin. Masson’s trichrome staining, Picrosirius red staining, and elevated pro-collagen 1α1 levels all demonstrated enhanced extracellular matrix accumulation in the dermis of irradiated limbs. These results establish a clear association between increased tissue stiffness and collagen deposition at the experimental end point. While dermal thickening was relatively modest, the pronounced increase in epidermal thickness suggests that different skin compartments undergo distinct remodeling responses following irradiation.

Interestingly, a slight reduction in contracture was observed toward the experimental endpoint. This finding may indicate the beginning of spontaneous recovery, as reported in other fibrosis models^33–35^. Alternatively, the repeated mechanical extension applied during weekly measurements may have exerted a rehabilitation-like effect, partially improving limb mobility independently of collagen accumulation. Further studies will be required to distinguish between these possibilities.

Although radiation-induced fibrosis often involves muscle in humans^36–39^ and in rodents^18,21,40–43^, our findings suggest that skin fibrosis is the primary driver of contracture in this model. Assessment of collagen deposition in muscle yielded inconsistent results (data not shown), and removal of the skin restored full limb extension, supporting the conclusion that changes in tibiofemoral joint angle predominantly reflect skin fibrosis (data not shown).

Several methods have previously been used to assess fibrosis in murine models, each with notable limitations. Semi-quantitative clinical scoring systems^44–48^, such as RTOG-based scales^49,50^, are simple but subjective and operator-dependent. Histological analyses provide robust structural information but are generally limited to endpoint evaluation and do not capture temporal progression. Functional assays based on limb extension offer quantitative insight but are highly sensitive to variability in positioning and applied force. Recent imaging-based approaches, such as optical coherence tomography^51–53^ or ultrasound^42,52^, have improved precision. However, their application remains limited and often requires specialized expertise. In this context, our method integrates controlled positioning with image-guided quantification, providing a reproducible, non-invasive, and longitudinal assessment of fibrosis that can be performed by any trained laboratory experimentalist. Compared with conventional limb extension assays, our method reduces variability through strict standardization and radiographic confirmation. Moreover, it enables continuous monitoring of the same animal, facilitating the identification of distinct phases of disease progression. This capability provides a valuable platform for mechanistic studies, and for evaluating potential therapeutic strategies targeting RISF.

Despite these advances, several limitations should be considered. First, the study was performed in a single mouse strain (C3H/HeJ), which may limit its generalizability across different genetic backgrounds. Second, the model relies on a single high-dose irradiation protocol rather than clinically relevant fractionated regimens, which may influence the kinetics and severity of fibrosis. Third, implementation of this approach requires access to a small animal image-guided irradiator equipped with X-ray imaging, which may restrict its accessibility in some research settings.

Future studies focusing on the critical time points identified in this work will be needed to better characterize the progression of RISF. For example, it is not yet clear whether collagen accumulation begins at 4 weeks, decreases afterward, and then increases again by week 8, or whether collagen levels remain persistently elevated from weeks 4 to 16.

In conclusion, this work provides a refined and reproducible method to assess RISF longitudinally, offering improved sensitivity and standardization compared with existing approaches. This platform has the potential to facilitate mechanistic studies and accelerate the development of therapies aimed at mitigating RISF.

## METHODS

### Animals

All methods were carried out in accordance with relevant guidelines and regulations. All animal procedures were approved by the Animal Care Committee at the University Health Network (Animal Use Protocol #3422) and were performed in accordance with ARRIVE^54^ guidelines and regulations. Twenty 8–10-week-old female C3H/HeJ mice (Jackson Laboratory) were used to generate a mouse hindlimb radiation-induced fibrosis model. Fifteen animals were irradiated, while five served as non-irradiated controls.

### Hindlimb Irradiation

A single irradiation treatment using two parallel opposed beams (dorsal and ventral) was administered to the left hindlimb of each mouse using a Small Animal Image-Guided Irradiator (SmART+, Precision X-Ray, Madison, Connecticut, USA). Treatment plans were generated using Advanced Treatment Planning software (ATP, Precision X-Ray, Madison, Connecticut, USA). Mice were placed in a custom-designed acrylic (Lucite) holder that allowed extension of the left hindlimb perpendicular to the torso. The SmART stage was adjusted so that the beam isocenter was aligned with the center of the left knee joint for each mouse. A 2-cm-diameter lead collimator was attached to the beam source to focus the radiation dose on the hindlimb while minimizing off-target exposure. C3H/HeJ mice received a total dose of 40 Gy delivered using a 225 kVp, 13 mA beam and a 0.3 mm copper filter. Irradiation was performed at a source-to-surface distance of 21.8 cm. The delivered dose rates were 3.29 Gy/min for the top beam and 3.04 Gy/min for the bottom beam.

### Hindlimb Extension Imaging

Mice were anesthetized using inhaled isoflurane (5% in oxygen for induction, 3% for maintenance, 1 L/min flow rate) prior to and during X-ray imaging. Prior to imaging, the stage positioning was adjusted such that the apparatus was centered to the X-ray field about the midsagittal plane, with the axial plane centered at the large screws attached to the device. Following induction of anesthesia, mice were placed in a prone position with their tails between the small guide pins. Weights of 7 g were attached to each hindlimb to promote leg extension. Fluoroscopic X-ray imaging was used to confirm proper mouse positioning, with lumbar spinal alignment along the midsagittal axis gridline and corresponding pelvic alignment parallel to the midsagittal plane. Two posterior-to-anterior (PA) fluoroscopic X-ray images were acquired weekly per mouse (one with and one without axis gridlines overlaid).

### Tibiofemoral Joint Angle Measurements

Tibiofemoral joint angles were measured (using the angle capture function of ImageJ software) at the intersection of two lines: (1) a line originating at the lateral malleolus, extending proximally through the long axis of the tibia, and (2) a line originating at the femoral head, extending distally through the long axis of the femur. Differences in tibiofemoral joint angle between the irradiated and contralateral non-irradiated hindlimbs were reported for each imaging session.

### Endpoint Tissue Harvest

At experimental endpoint (16 weeks), mice were euthanized via cervical dislocation under high-dose isoflurane anesthesia. Both hindlimbs were shaved, and skin samples were dissected. Harvested tissues were either snap-frozen and stored at −80°C for ELISA or fixed in 10% neutral buffered formalin for 24 hours, transferred to 70% ethanol, and subsequently processed for paraffin embedding for histological analysis. Skin samples were collected from both hindlimbs of non-irradiated control mice, and from both the irradiated and contralateral non-irradiated hindlimbs of each irradiated mouse.

Due to a paraffin embedding failure, tissue from one mouse could not be processed; therefore, histological analyses were performed on 4 irradiated and 5 non-irradiated mice. For ELISA, samples from 5 irradiated and 5 non-irradiated mice were analyzed.

### Masson’s Trichrome Staining

To assess collagen and collagen fiber presence, a Masson’s trichrome stain kit (Abcam, Cat# ab150686, Cambridge, UK) was used. Skin sections (4 µm) from both irradiated and non-irradiated mice were prepared and mounted on slides. Slides were incubated overnight at 60°C, then subjected to standard deparaffinization and rehydration.

Following the manufacturer’s instructions, slides were incubated in pre-warmed Bouin’s solution at 60°C for 1 hour, then rinsed. Nuclei were stained with Weigert’s hematoxylin for 5 minutes, followed by staining of cytoplasm and muscle fibers with Biebrich scarlet/acid fuchsin solution. Slides were then treated with phosphomolybdic acid, stained with aniline blue to visualize collagen and fibroblasts, treated with acetic acid, and dehydrated through a graded ethanol series before mounting and coverslipping.

### Picrosirius Red (PSR) Staining

Picrosirius red (PSR) staining viewed under polarized light microscopy is a standard method for evaluating collagen fiber deposition in tissues. Collagen fibers in mouse skin sections were stained using a commercial PSR staining kit (Abcam, Cat# ab150681, Cambridge, UK). Following the manufacturer’s instructions, sections were deparaffinized and rehydrated through a graded ethanol series, then incubated in Picrosirius red solution for 1 hour. Slides were subsequently rinsed in two changes of acetic acid, dehydrated through a graded ethanol series, cleared in xylene, and mounted and coverslipped.

### Polarized Light Microscopy

PSR-stained sections were examined using a widefield microscope (Axio Imager, Carl Zeiss, Oberkochen, Germany) equipped with a digital camera, rotating polarizer, and high-color-rendering LED under linearly polarized light. To simultaneously visualize collagen types I and III, imaging was performed in black-and-white mode to capture birefringent collagen fibers at maximum intensity without pixel saturation against a dark background.

For each sample, one image was acquired under standard brightfield illumination, followed by a second image under cross-polarized light. To capture the full cross-sectional area of the skin, images were acquired at 4x magnification and stitched into a 4×4 composite image for subsequent collagen analysis.

### Collagen Fiber Deposition Quantification

For collagen deposition assessment, a region of interest (ROI) was drawn encompassing the dermal region only. Collagen deposition was calculated for both staining methods as the number of positive pixels within the ROI divided by the ROI length (Collagen deposition = Positive pixels ROI / Length ROI).

#### Masson’s trichrome

Collagen fiber analysis was performed using Aperio ImageScope image analysis software (Leica Biosystems, Vista, CA, USA). The PositivePixel Count v9 algorithm was optimized to identify collagen based on the following parameters: Hue = 0.6, Hue Width = 0.25, Color Saturation Threshold = 0.15, Iwp (high) = 220, and Isp (low) = 0.

#### Picrosirius/Polarized images

Image analysis was performed using HALO digital image analysis software (v3.0311; Indica Labs, Albuquerque, New Mexico, USA) with the Area Quantification module (v2.3.1). Reference color settings were verified using the software’s real-time tuning features, and analysis parameters were optimized before a single finalized algorithm was uniformly applied to all images.

### ELISA Pro-Collagen 1 Alpha 1 (ab210579)

Skin samples collected at experimental endpoint were weighed and lysed in lysis buffer at a ratio of 400 µL per 10 mg of tissue. Mechanical homogenization was performed using a TissueRuptor II (Qiagen, Hilden, Germany), followed by sonication on ice for 30 minutes. Lysates were centrifuged at maximum speed, and the clarified supernatant was collected and stored at −80°C until use. For ELISA, 4 µL of lysate was diluted in 200 µL of diluent buffer, and the assay was performed according to the manufacturer’s instructions (Abcam, Cambridge, UK).

### Statistical Analyses

Statistical comparisons between groups were performed using one-way ANOVA followed by Bonferroni’s multiple comparisons test. All analyses and graphs were generated using GraphPad Prism (GraphPad Software, Boston, Massachusetts, USA).

## ABBREVIATIONS LIST

IR: Irradiated
non-IR: non-irradiated
RT: Radiation therapy
RISF: Radiation-induced skin fibrosis
RTOG: Radiation Therapy Oncology Group

## ACKNOWLEDGEMENTS

We thank the UHN machine shop for building the custom restraint apparatus.

We thank Dr. Jayme Shaughnessy for her contribution to the conceptual design of the restraint apparatus and insight with respect to biomechanics and anatomy.

## DATA AVAILABILITY

The data will be made available upon request to the corresponding author.

## AUTHOR CONTRIBUTIONS

PAB, JW, and WS participated to data collection, data analysis and interpretation. PAB, JW, KWY, and FFL were responsible for conceptualization. PAB, KWY, and FFL wrote the first draft of the manuscript. All authors were involved in the revision and approval of the final manuscript.

## REFERENCES

1. Delaney, G., Jacob, S., Featherstone, C. & Barton, M. The role of radiotherapy in cancer treatment. Cancer 104, 1129–1137 (2005).

2. Lapierre, A. et al. Improving Patients’ Life Quality after Radiotherapy Treatment by Predicting Late Toxicities. Cancers (Basel). 14, (2022).

3. Miao, H. et al. Deciphering the cellular mechanisms underlying fibrosis-associated diseases and therapeutic avenues. Pharmacol. Res. 163, 105316 (2021).

4. Yarnold, J. & Vozenin Brotons, M.-C. Pathogenetic mechanisms in radiation fibrosis. Radiotherapy and Oncology 97, 149–161 (2010).

5. Kreuder, L., Bissey, P.-A., Yip, K. W. & Liu, F.-F. Exploring radiation-induced fibrosis: biological mechanisms and new frontiers in research and therapeutics. Int. J. Radiat. Biol. 1–16 (2025) doi:10.1080/09553002.2025.2540353.

6. Fijardo, M. et al. The clinical manifestations and molecular pathogenesis of radiation fibrosis. EBioMedicine 103, (2024).

7. Zhao, X., Kwan, J. Y. Y., Yip, K., Liu, P. P. & Liu, F.-F. Targeting metabolic dysregulation for fibrosis therapy. Nat. Rev. Drug Discov. 19, 57–75 (2020).

8. Wang, W. et al. Proteomic profiling of radiation-induced skin fibrosis in rats: Targeting the ubiquitin-proteasome system. Int. J. Radiat. Oncol. Biol. Phys. 95, 751–760 (2016).

9. Sheng, X. et al. Establishment and characterization of a radiation-induced dermatitis rat model. J. Cell. Mol. Med. 23, 3178–3189 (2019).

10. de Andrade, C. B. V. et al. Radiotherapy-induced skin reactions induce fibrosis mediated by TGF-β1 cytokine. Dose-Response 15, (2017).

11. Reina, N. et al. Validation of a dynamic joint contracture measuring device in a live rabbit model of arthrofibrosis. Journal of Orthopaedic Research 36, 2186–2192 (2018).

12. Fujita, K. et al. A new rabbit model of impaired wound healing in an X-ray-irradiated field. PLoS One 12, e0184534.(2017).

13. Meirelles, R. P. de C. et al. Experimental model of cutaneous radiation injury in rabbits. Acta Cir. Bras. 28, (2013).

14. Kim, J. W. et al. Development of a porcine skin injury model and characterization of the dose-dependent response to high-dose radiation. J. Radiat. Res. 54, 823–831 (2013).

15. Thanik, V. D. et al. A novel mouse model of cutaneous radiation injury. Plast. Reconstr. Surg. 127, 560–568 (2011).

16. Chang, H. P., Cho, J. H., Lee, W. J., Roh, H. & Lee, D. W. Development of an easy-to-handle murine model for the characterization of radiation-induced gross and molecular changes in skin. Arch. Plast. Surg. 45, 403–410 (2018).

17. Lavin, C. V. et al. A comparative analysis of deferoxamine treatment modalities for dermal radiation-induced fibrosis. J. Cell. Mol. Med. 25, 10028–10038 (2021).

18. Surucu, Y. et al. Establishment of a Robust and Reproducible Model of Radiation-Induced Skin and Muscle Fibrosis. JoVE e64251 (2022) doi:10.3791/64251.

19. Horton, J. A. et al. Inhibition of radiation-induced skin fibrosis with imatinib. Int. J. Radiat. Biol. 89, 162–170 (2013).

20. Kumar, S. et al. Radiation-induced skin injury in the animal model of scleroderma: implications for post-radiotherapy fibrosis. Radiation Oncology 3, 40 (2008).

21. Wang, Z. et al. The Value of MR-DWI and T1 Mapping in Indicating Radiation-Induced Soft Tissue Injury. Front. Oncol. 11, (2021).

22. Zhao, X. et al. Metabolic regulation of dermal fibroblasts contributes to skin extracellular matrix homeostasis and fibrosis. Nat. Metab. 1, (2019).

23. Stone, H. B. Leg contracture in mice: an assay of normal tissue response. International Journal of Radiation Oncology*Biology*Physics 10, 1053–1061 (1984).

24. Horton, J. A. et al. Quercetin Inhibits Radiation-Induced Skin Fibrosis. Radiat. Res. 180, 205–215 (2013).

25. Ueno, M., Nakanishi, I. & Matsumoto, K. A New Approach for Quantifying Radio-Biological Effects Using the Time Course of Mouse Leg Contracture. Biol. Pharm. Bull. 41, 368–373 (2018).

26. Borrelli, M. R. et al. Fat grafting rescues radiation-induced joint contracture. Stem Cells 38, 382–389 (2020).

27. Chung, E. J., White, A. O. & Citrin, D. E. Chapter 9 -Methods to assess radiation-induced fibrosis in mice. in Methods in Cell Biology (eds. Sato, A., Kraynak, J., Marciscano, A. E. & Galluzzi, L.) vol. 180 113–126 (Academic Press, 2023).

28. Burke, O. M. et al. Radiotherapy-Induced Skin Fibrosis: Pathophysiology, Emerging Therapeutics, and the Role of Dermatology. Am. J. Clin. Dermatol. (2026) doi:10.1007/s40257-026-01007-4.

29. Cheng, J., Dong, J., Fang, Y., Zhang, X. & Dang, X. Radiation-induced skin injury: a review of pathophysiology, assessment, management, and re-irradiation protocols. Front. Oncol. Volume 15-2025, (2026).

30. Wang, Y. et al. Deciphering the fibrotic process: mechanism of chronic radiation skin injury fibrosis. Front. Immunol. Volume 15-2024, (2024).

31. Qu, X. M. et al. Effects of low-intensity swimming on radiation-induced leg contracture in mice. Chin J Dent Res. 14(1):41–5, (2011).

32. Ando, K., Yoshida, Y., Hirayama, R., Koike, S. & Matsufuji, N. Dose- and LET-dependent changes in mouse skin contracture up to a year after either single dose or fractionated doses of carbon ion or gamma rays. J. Radiat. Res. 63, 221–229 (2022).

33. Tan, Q. et al. Spontaneous Lung Fibrosis Resolution Reveals Novel Antifibrotic Regulators. Am. J. Respir. Cell Mol. Biol. 64, 453–464 (2021).

34. Li, Q. et al. Cellular and molecular mechanisms of fibrosis and resolution in bleomycin-induced pulmonary fibrosis mouse model revealed by spatial transcriptome analysis. Heliyon 9, (2023).

35. Li, K. et al. Scar-associated endothelial-stellate cellular crosstalk drives fibrosis resolution in MASH. Cell Rep. 45, (2026).

36. Muehlebach, M. E. et al. Radiation-Induced Fibrosis (RIF) in Head and Neck Squamous Cell Carcinoma (HNSCC): A Review. Cells 14, (2025).

37. Schellen, C. et al. Management of dysphagia in head and neck cancer: current and future perspectives. Front. Oncol. Volume 16-2026, (2026).

38. Stubblefield, M. D. Radiation Fibrosis Syndrome: Neuromuscular and Musculoskeletal Complications in Cancer Survivors. PM&R 3, 1041–1054 (2011).

39. Che, Z. et al. The Quantification of Radiation Fibrosis Using Clinically Indicated Magnetic Resonance Imaging for Head and Neck Cancer Patients. Dysphagia 39, 1025–1034 (2024).

40. Zhou, Y. et al. Radiation-induced muscle fibrosis rat model: establishment and valuation. Radiation Oncology 13, 160 (2018).

41. Soejima, S. et al. Swallowing-related muscle inflammation and fibrosis induced by a single dose of radiation exposure in mice. Lab. Anim. Res. 40, 12 (2024).

42. Martins-Bach, A. B. et al. Non-invasive assessment of skeletal muscle fibrosis in mice using nuclear magnetic resonance imaging and ultrasound shear wave elastography. Sci. Rep. 11, 284 (2021).

43. Murakoshi, Y., Yoshikawa, R., Mori, T. & Iwasaki, R. Feasibility study for inducing the skeletal muscle fibrosis via irradiation using two mouse strains. Jpn. J. Radiol. 40, 466–475 (2022).

44. Sahlertz, M. et al. Automated acute skin toxicity scoring in a mouse model through deep learning. Radiat. Environ. Biophys. 64, 45–53 (2025).

45. Dombrowsky, A. C. et al. Acute Skin Damage and Late Radiation-Induced Fibrosis and Inflammation in Murine Ears after High-Dose Irradiation. Cancers (Basel). 11, (2019).

46. Wong, J. H. et al. Longitudinal multimodal characterization of radiation dermatitis in the C57BL/6J mouse model. bioRxiv 2025.11.08.687376 (2025) doi:10.1101/2025.11.08.687376.

47. Wang, G. et al. A novel murine tail model for radiation-induced skin injury following localized irradiation at varying doses. bioRxiv 2025.01.10.632342 (2025) doi:10.1101/2025.01.10.632342.

48. Lawrence, J. et al. Radiation dermatitis in the hairless mouse model mimics human radiation dermatitis. Sci. Rep. 14, 24819 (2024).

49. Pai, P. Ashwini. N. et al. Establishing a robust preclinical model to investigate early and late radiation-induced skin reactions. Sci. Rep. 16, 9064 (2026).

50. Juvkam, I. S. et al. A preclinical model to investigate normal tissue damage following fractionated radiotherapy to the head and neck. J. Radiat. Res. 64, 44–52 (2023).

51. Demidov, V. et al. Preclinical quantitative in-vivo assessment of skin tissue vascularity in radiation-induced fibrosis with optical coherence tomography. J. Biomed. Opt. 23, 106003 (2018).

52. Schuetzenberger, K. et al. Comparison of optical coherence tomography and high frequency ultrasound imaging in mice for the assessment of skin morphology and intradermal volumes. Sci. Rep. 9, 13643 (2019).

53. Chawla, H. S. et al. Assessment of skin fibrosis in a murine model of systemic sclerosis with multifunctional optical coherence tomography. J. Biomed. Opt. 30, 036007 (2025).

54. Kilkenny Carol and Browne, W. J. A. N. D. C. I. C. A. N. D. E. M. A. N. D. A. D. G. Improving Bioscience Research Reporting: The ARRIVE Guidelines for Reporting Animal Research. PLoS Biol. 8, 1–5 (2010).

