## Supplementary Figures for "Tibiofemoral Joint Angle Measurement as a Novel Method to Assess Radiation-Induced Skin Fibrosis Severity in C3H/HeJ Mice"

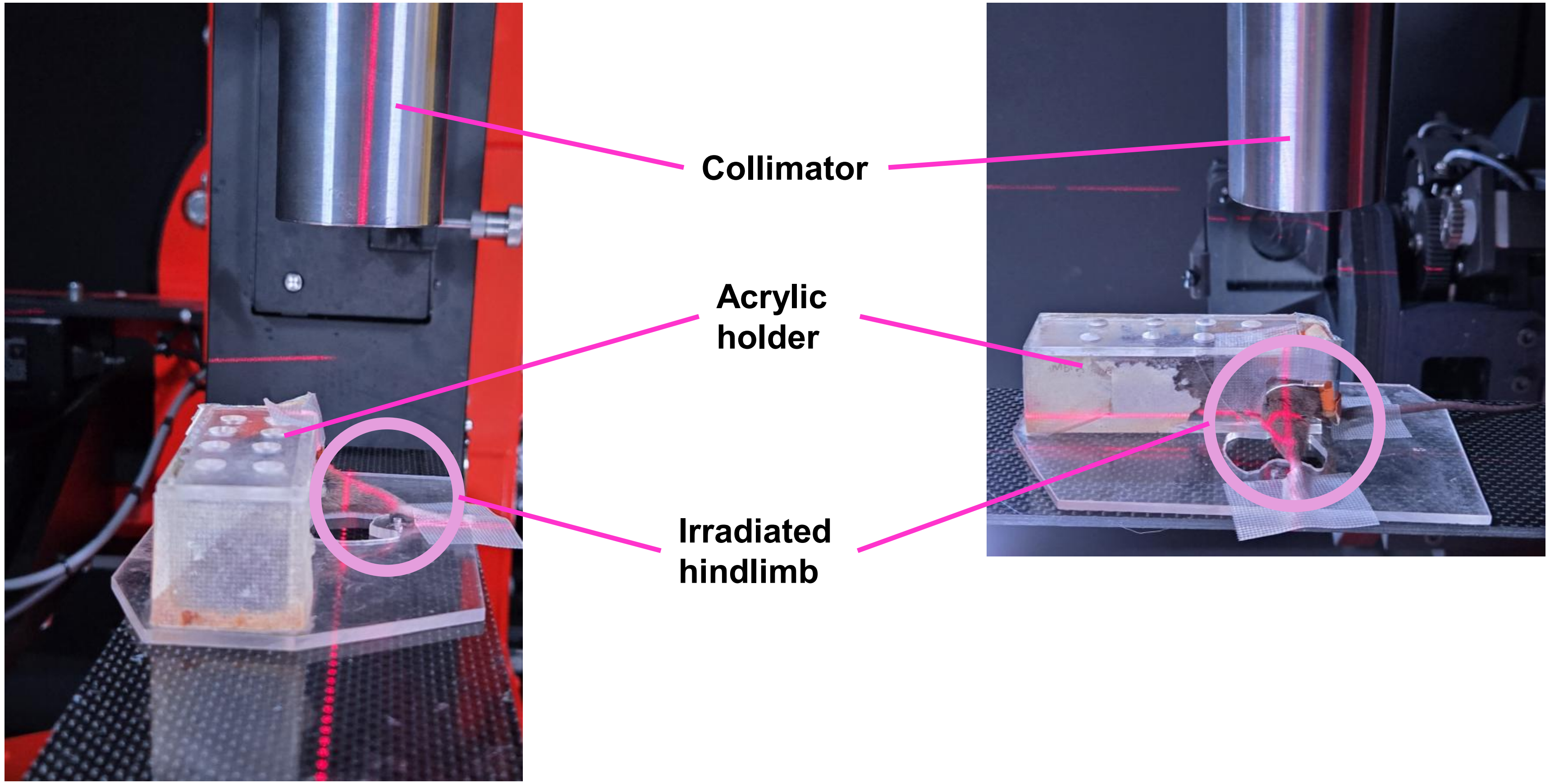



Supplementary Figure 1: Acrylic holder protects mouse while letting left leg expose during irradiation.

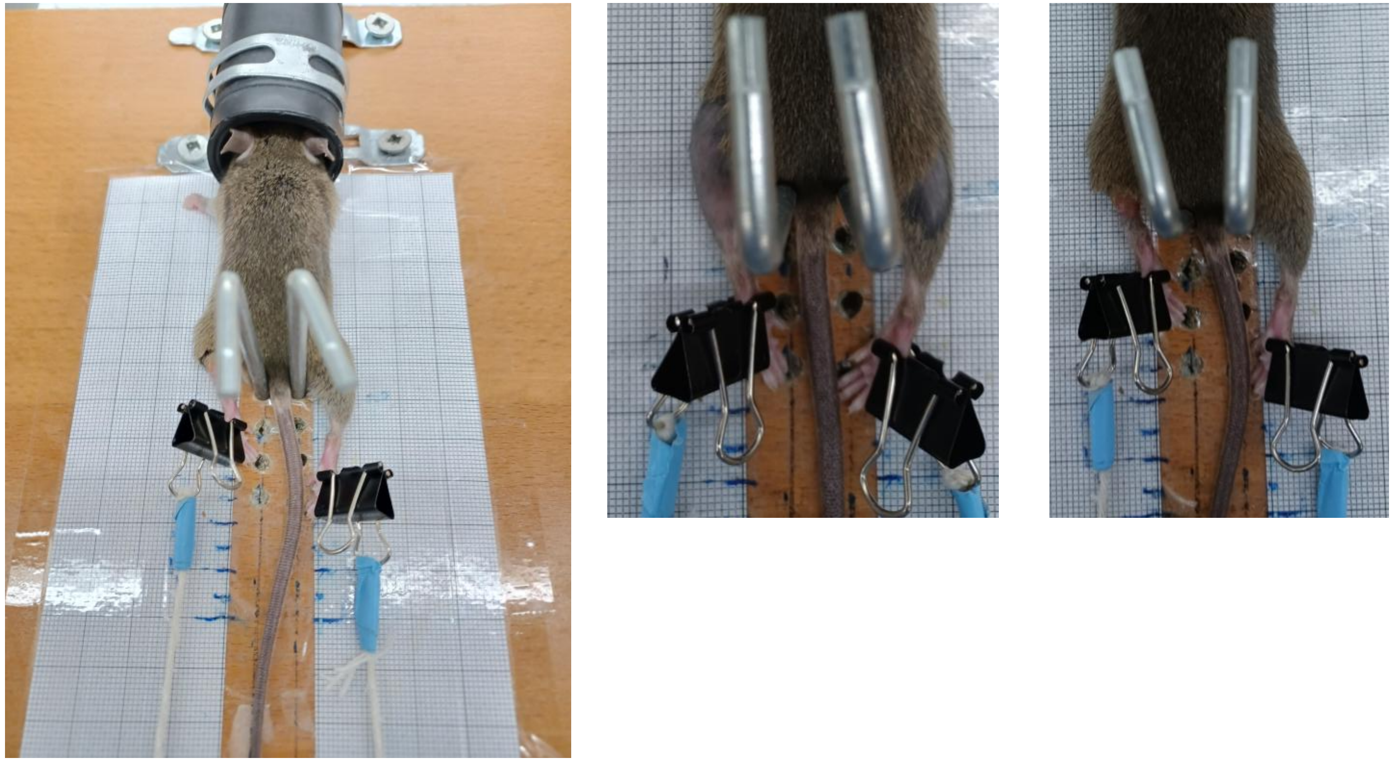

Supplementary Figure 2: Common jig used to assess leg extension.

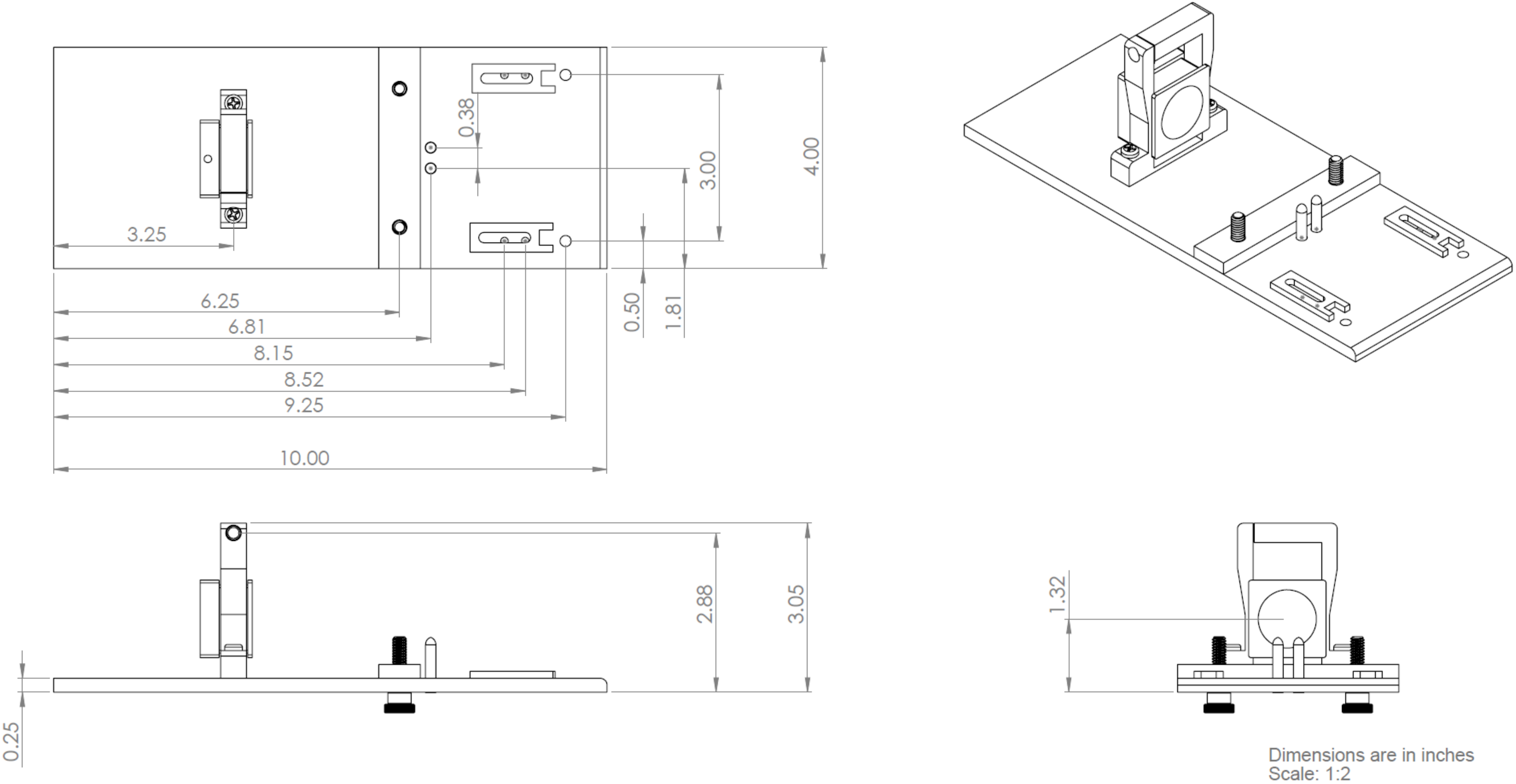



Supplementary Figure 3: New custom restraint apparatus.

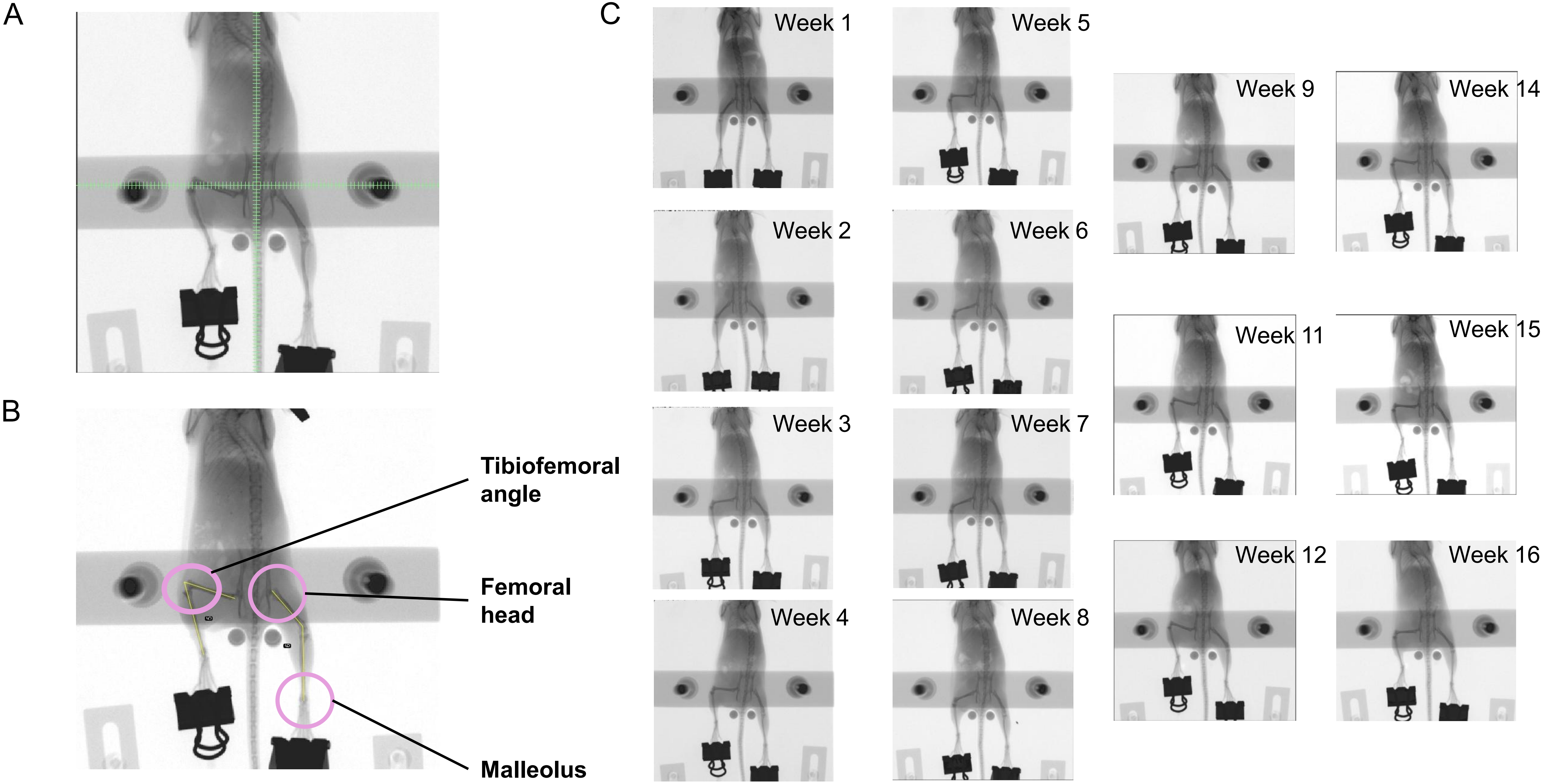



Supplementary Figure 4: Tibiofemoral joint angle measurement method after hindlimb irradiation.

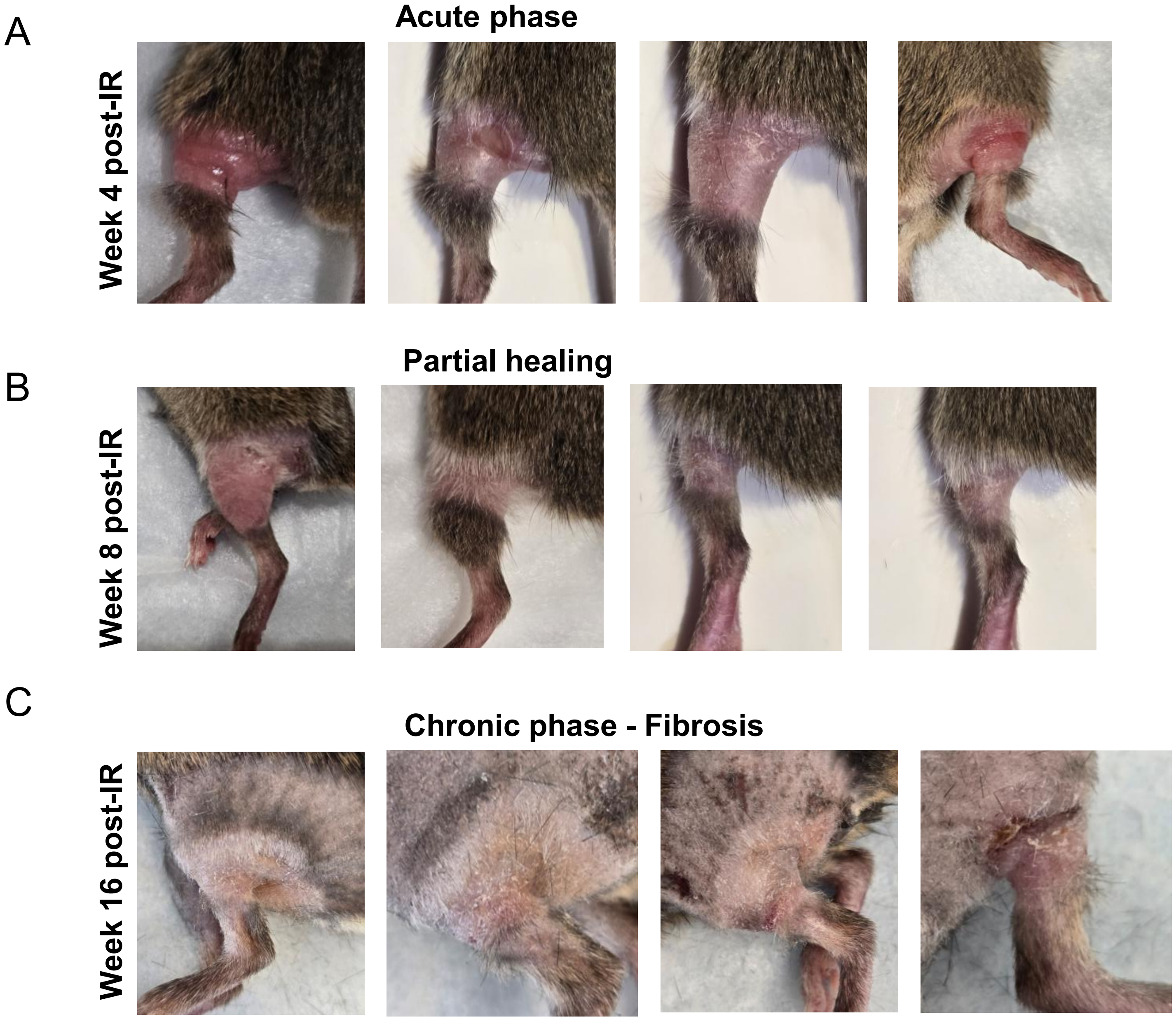


Supplementary Figure 5: Skin assessment following hindlimb irradiation.

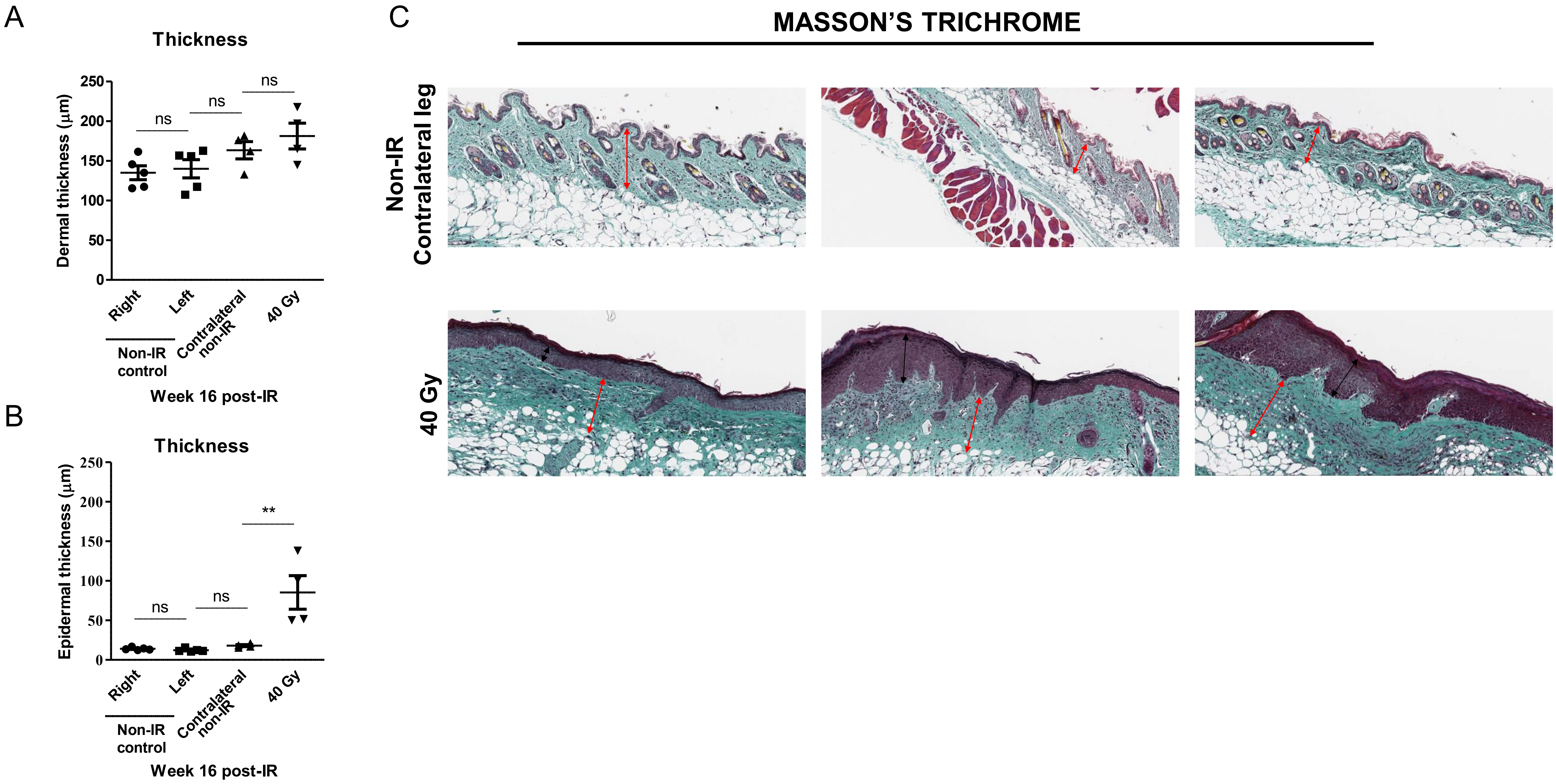


Supplementary Figure 6: Skin thickness following hindlimb irradiation.
